# Comparative transcriptomic and proteomic profiling of primordial and primary follicles in mice

**DOI:** 10.64898/2026.12.22.776180

**Authors:** Sooah Ko, Kerem Yucebas, Emma Parry, Edgar Diaz Miranda, Faith Wilson, Grace Dyer, Lei Lei

**Affiliations:** University of Missouri School of Medicine, Columbia, MO, USA; Department of Obstetrics, Gynecology, and Women’s Health, University of Missouri School of Medicine, Columbia, MO, USA; Division of Biological Sciences, University of Missouri, Columbia, MO, USA; NextGen Precision Health, University of Missouri, Columbia, MO, USA

**Keywords:** transcriptome, proteome, primordial follicles, primary follicles, mice

## Abstract

In female mammals, adult ovarian function is sustained by a pool of dormant primordial follicles. A fraction of primordial follicles activates periodically to become primary follicles, which further undergo folliculogenesis to support oocyte maturation and hormone production. Well-regulated primordial follicle dormancy and activation are essential for females’ reproductive function and ovarian longevity. Mechanisms underlying how primordial follicles maintain dormancy for years and how a fraction of them activate for development remain to be better characterized. In the present study, we mechanically isolated ovarian cortex primordial follicles and primary follicles from postnatal day 8 mouse ovaries and conducted comparative profiling of their transcriptomes and proteomes. Our analysis revealed that 1306 and 1071 mRNAs had significantly upregulated expression in primordial follicles and primary follicles, respectively; 628 and 837 proteins had significantly upregulated expression in primordial follicles and primary follicles, respectively; 187 and 120 genes had significantly upregulated expression at both mRNA and protein levels in primordial follicles and primary follicles, respectively; and 22 and 14 genes had upregulated mRNA but downregulated protein expression in primordial follicles and primary follicles, respectively. These results indicate that dormant primordial follicles remain transcriptionally and translationally active, and that translational regulation may exist in both primordial follicles and primary follicles to a similar extent. Pathway analysis suggests that the expression of genes involved in primordial follicle dormancy was minimally regulated at the translational level. The present study provides datasets for future studies investigating translational regulation of primordial follicle dormancy and activation using advanced profiling platforms.

## Introduction

In mammalian females, normal ovarian function is sustained by a pool of primordial follicles, also known as the ovarian reserve. Primordial follicles form in the fetal and neonatal ovaries, where each primary oocyte is enclosed by a single layer of pregranulosa cells. The majority of these primordial follicles become dormant after follicle formation, while a small fraction activates periodically for follicle development ^1,2^. Upon primordial follicle activation, increased RNA and protein synthesis are observed in the primary oocyte, and pregranulosa cells transition from a squamous to a cuboidal shape and undergo proliferation ^2,3^. The activated follicles develop through primary, secondary, preantral, and antral stages to reach the final ovulatory follicle stage^4^. Aside from activation and subsequent ovulation, the loss of primordial follicles due to oocyte death caused by aging, environmental factors, genetic factors, and cancer treatment, all of which lead to diminished ovarian function ^5–9^. Cellular mechanisms underlying primordial follicle dormancy, activation, and death are fundamentally important for understanding ovarian diseases and dysfunction associated with the ovarian reserve.

Primordial follicle dormancy is regulated by both intrinsic signals in the primary oocyte and extrinsic factors from surrounding pregranulosa cells and later-stage follicles. Tensin homolog deleted on chromosome 10 (PTEN)/phosphatidylinositol 3 kinase (PI3K) pathway is one of the major pathways involved in oocyte dormancy ^10,11^. In mice, oocyte-specific depletion of *Pten* caused primordial follicle overactivation and thus premature depletion of ovarian reserve in adult mouse ovaries ^12,13^. Similarly, inhibition of PTEN using the small-molecule inhibitor bisperoxovanadium (HOpic) (bpV (HOpic)) in culture was shown to activate primordial follicles in bovine, swine, sheep, and human ovarian tissues. However, increased DNA damage and follicle atresia were observed in growing follicles activated by this approach ^14–18^. In primary oocytes, the PTEN/PI3K pathway regulates oocyte activation primarily through its downstream targets RAC-alpha serine/threonine-protein kinase (AKT) and Forkhead box protein O3 (FOXO3) ^10,11^.

In adult mouse ovaries, FOXO3 is located just in the nucleus of the dormant primary oocyte ^13^. When PI3K converts phosphatidylinositol 4,5-bisphosphate (PIP2) into phosphatidylinositol 3,4,5-trisphosphate (PIP3), it activates AKT, which further phosphorylates FOXO3. The phosphorylated FOXO3 shuttles from the nucleus to the cytoplasm in the activated primary oocytes and remains in the cytoplasm in the oocytes of primary and developing follicles ^13,19^.

Anti-müllerian hormone (AMH) and Forkhead box L2 (FOXL2) are two somatic factors involved in primordial follicle dormancy. AMH is expressed in the granulosa cells of developing follicles in the postnatal and adult mouse ovary, and was found to inhibit primordial follicle activation in cultured mouse, rat, and human ovaries ^20–22^. FOXL2 is expressed in the pregranulosa cells of primordial follicles, granulosa cells of developing follicles, and some interstitial cells ^23,24^.

Primordial follicle overactivation was observed in mouse models with *Foxl2* depletion or disruption, and in mice with *AMH* depletion ^20,23,25,26^.

Other pathways involved in primordial follicle dormancy include the mouse target of rapamycin complex 1 (mTORC1) and Hippo-YAP (Yes-associated protein) pathways. Elevated mTORC1 activity in primary oocytes or pregranulosa cells causes over-activation and early depletion of primordial follicles ^27–29^. The Hippo-YAP pathway is primarily involved in response to follicle activation caused by reduced mechanical forces around primordial follicles ^30–32^. In addition, the mitogen-activated protein kinase (MAPK3/1) pathway, the 5’-adenosine monophosphate-activated protein kinase (AMPK) pathway ^33^, cell division cycle 42 (CDC42) ^34^, insulin-like growth factor (IGF)^35^, transforming growth factor beta 1 (TGFB1) ^36^, liver kinase B1 (LKB1) ^37^, the cyclin-dependent kinase inhibitor 1B (p27) ^38^, and semaphorin 6C (Sema6c) ^39^ were shown to regulate primordial follicle activation through PTEN/PI3K or mTOR pathways ^11^.

Transcriptional and translational regulations play essential roles in cellular function and tissue development. Previous studies have uncovered the expression and distribution of RNA-binding proteins in oocytes of primordial follicles, suggesting their roles in translational regulation and oocyte dormancy. A study by Kato et al., showed that ELAVL2 (embryonic lethal and abnormal vision-like 2), DDX6 (probable ATP-dependent RNA helicase DDX6), AGO2 (protein argonaute-2), and DCP1A (mRNA-decapping enzyme 1A) form large P-body-like granules in primary oocytes prior to primordial follicle formation in neonatal mouse ovaries. The loss of *Elavl2* led to follicle depletion by postnatal day 7; and the loss of *Ddx6* caused premature oocyte activation/growth and follicle depletion by 3 weeks ^40^. Flemr et al. found that P-bodies, which contained GW182 (Protein Gawky), DCP1A, AGO2, and DDX6, were present in dormant primary oocytes of neonatal mouse ovaries. These P-bodies were gradually lost as oocytes entered the growth phase and were absent in germinal vesicle (GV)-stage oocytes ^41^. Our previous study characterized the expression of RNA-binding proteins involved in translational regulation in mouse primordial follicles, and found that FMRP (fragile X messenger ribonucleoprotein 1), GW182, and DDX6 showed even distribution in primary oocytes, whereas MILI (Piwi-like protein 2), AGO2, DCP1A, and DCP2 (mRNA-decapping enzyme 2) were in granules. In particular, the mRNA capping enzyme and DCP1A detected by an antibody targeting 300-400 amino acids of human DCP1A were highly enriched in the Balbiani body (B-body) of quiescent primary oocytes ^42^. In addition, RNA storage and translational regulation were shown to be involved in oocyte development and maturation, including via the transient Zollo-body in oocytes of early secondary follicles, and mitochondria-associated membraneless compartment (MARDO) and DCP1-bodies in GV-stage mouse oocytes ^43–45^.

Translational regulation is crucial for adjusting protein expression and enabling flexibility in cellular processes under different conditions and stressors. Currently, profiling mRNAs and protein expression simultaneously at the single-cell level remains highly challenging. In the present study, we conducted comparative transcriptomic and proteomic profiling of ovarian cortex primordial follicles and primary follicles isolated from postnatal day 8 (P8) mouse ovaries, with the goal of uncovering potential translational regulation of follicle dormancy. The comparative multi-omics data from the present study revealed biological processes and pathways that may be subject to varying degrees of translational regulation in dormant primordial follicles and actively growing primary follicles. These results will aid in investigating the translational regulation of follicle dormancy and activation using advanced experimental approaches in future studies.

## Materials and Methods

### Animals

Female and male CD-1 mice (CD-1^®^ IGS, strain code: 022, 6 weeks old) were acquired from Charles River Laboratories and housed in a 1:1 ratio for experimental breeding. All animal experiments were approved by the Institutional Animal Care & Use Committee (IACUC) at the University of Missouri (protocol number: 36647) and the University of Michigan (PRO00008693). The experiments were conducted in accordance with the University of Missouri and the University of Michigan Guides for the Care and Use of Laboratory Animals. We have complied with all relevant ethical regulations for animal use.

### Cryosectioning and antibody staining

The ovaries were removed from the mice at postnatal day 8 and placed in cold phosphate-buffered saline (PBS). The fat tissues surrounding the ovaries were dissected and removed using a pair of fine insulin needles under a stereomicroscope. Tissues were fixed in 4% paraformaldehyde (Electron Microscopy Sciences, 15714-S) for 2 hrs at 4 degrees. After briefly washing in PBS, the tissues were transferred to 30% sucrose in PBS for overnight incubation at 4 degrees. The next day, the tissues were embedded in O.C.T. compound (Fisher Scientific, 23-730-571) for cryosectioning. Serial sections were cut at 10 µm from the entire ovary. Sections at the 5^th^ interval were collected for antibody staining. The sections were co-stained with primary antibodies to DDX4 (Abcam, ab13840, 1/400 dilution) and FOXL2 (Abcam, ab5096, 1/400 dilution) at 4 degrees overnight. The next day, the sections were co-stained with secondary antibodies: Donkey anti-rabbit Alexa Fluor 488 (Jackson ImmunoResearch, 711-546-152, 1/500 dilution) and Donkey anti-goat Rhodamine (Jackson ImmunoResearch, 705-025-003, 1/500 dilution) at room temperature for one hour. The sections were further stained with DAPI (Thermo Scientific, 62248, 1/1000 dilution) at room temperature for 5 min. The stained sections were mounted using VECTASHIELD antifade mounting medium (Vector Laboratories, H-1000).

### Isolation of ovarian cortex primordial follicles and primary follicles

Ovaries from postnatal day 8 were collected and kept in PBS and on ice for follicle isolation. Based on the histology, the cortex layer of the ovary, where primordial follicles reside, was separated from the medulla region using fine insulin needles (Figure 1 A-C). Primary follicles were recognized by their large oocyte size and single layer of cuboidal granulosa cells. Individual primary follicles without primordial follicles attached were collected (Figure 1D). Dissected primary follicles and ovarian cortex primordial follicles were placed in 1.5 ml Eppendorf tubes, respectively. The tubes were briefly spun to settle the tissues at the bottom. After carefully removing PBS under a stereomicroscope, the tubes containing follicles were snap-frozen in liquid nitrogen and then stored at −80°C.

**Figure 1.**
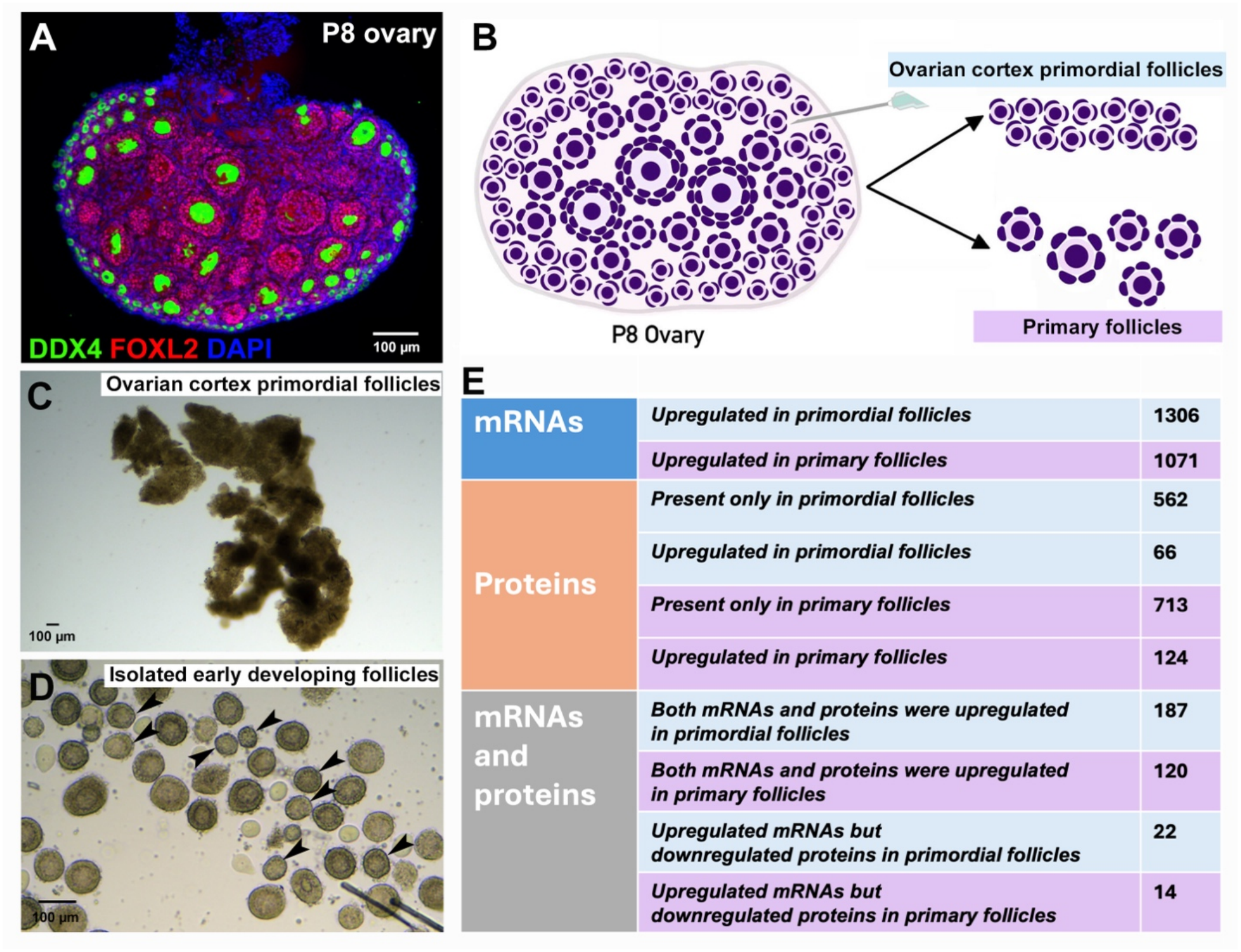
Transcriptomic and proteomic profiling of cortex primordial follicles and primary follicles in mice. (**A**) A histological cross-section of the postnatal day 8 (P8) mouse ovary stained with an antibody to DDX4, which labels oocytes (green); and an antibody to FOXL2, which labels pregranulosa and granulosa cells (red). Nuclei (blue) were stained with DAPI. Interstitial cells also showed slight positivity for FOXL2. (**B**) Diagram of mechanical isolation of cortex primordial follicles and primary follicles in P8 ovaries. (**C**) Isolated cortex primordial follicles in clusters. (**D**) Isolated early developing follicles. Primary follicles (arrowheads) were recognized by a single layer of granulosa cells that are about 50 to 80 µm. (**E**) Summary of mRNAs and proteins identified in primordial follicles and primary follicles, respectively.

### Proteomic profiling by mass spectrometry

Follicle samples were submitted to the Proteomic & Peptide Synthesis Core at the University of Michigan Medical School for proteomic analysis. Ovarian cortex primordial follicles and primary follicles pooled from three independent collections (∼20 mice per collection) were profiled. Tissues were suspended in 50 µl of modified RIPA buffer (2% SDS, 150 mM NaCl, 50 mM Tris-HCl, pH 8, 1X Roche Complete protease inhibitor) and homogenized using a sonic probe. The protein concentration of each tissue extract was determined by Qubit fluorometry. A total of 80.5 µg and 57.0 µg of protein in a volume of 50 µl were yielded from the ovarian cortex primordial follicle and primary follicle groups, respectively. 20 µg of each sample was processed by SDS-PAGE on a 10% Bis-Tris NuPAGE gel with the MES (2-(N-morpholino) ethanesulfonic acid) buffer system. The gel was run approximately 5 cm. The mobility region was excised into 20 equal sized segments and in-gel digestion was performed on each using a robot with the following protocol: 1) washed with 25 mM ammonium bicarbonate followed by acetonitrile; 2) reduced with 10 mM dithiothreitol at 60°C followed by alkylation with 50 mM iodoacetamide at room temperature; 3) digested with trypsin at 37°C for 4 hrs; 4) quenched with formic acid and analyzed without further processing. For mass spectrometry, half of each gel digest was analyzed by nano LC-MS/MS using a Waters NanoAcquity HPLC system interfaced to a Thermo Fisher Q Exactive. Peptides were loaded on a trapping column and eluted over a 75 µm analytical column at 350 nL/min; both columns were packed with Luna C18 resin. The mass spectrometer was operated in data-dependent mode, with the Orbitrap operating at 70,000 FWHM and 17,500 FWHM for MS and MS/MS, respectively. The fifteen most abundant ions were selected for MS/MS. The mass spectrometry data were searched using a local copy of Mascot with the following parameters: 1) enzyme: trypsin/P; 2) database: swissProt mouse (concatenated forward and reverse plus common contaminants); 3) fixed modifications: carbamidomethyl (C); 4) variable modifications: oxidation (M), acetyl (N-term), pyro-glu (N-term Q), deamidation (N,Q); 5) mass values: monoisotopic; 6) peptide mass tolerance: 10 ppm; 7) fragment mass tolerance: 0.02 Da; and 8) max missed cleavages: 2. Mascot DAT files were parsed into Scaffold (Proteome software) for validation and filtering to create a non-redundant list per sample. Data were filtered using at least 1% protein and peptide false discovery rate (FDR) and required at least two unique peptides per protein. iPathwayGuide (version: 111725566, Advaita Corporation 2024) was used for gene ontology analysis.

### RNA sequencing and data analysis

Total RNA was isolated from ovarian cortex primordial follicles and primary follicles using the RNeasy Mini Kit (Qiagen, 74104). Follicles from two independent collections (∼10 mice per collection) were suspended in the lysis buffer and pooled as one sample/replicate. Total RNA samples of four replicates were submitted to the University of Michigan DNA sequencing core for sequencing analysis. The RNA samples were processed using the SMARTer Stranded total low input (10-100 ng) kit (Takara Bio) and sequenced on the Illumina HiSeq 4000 platform, with paired-end, 50-cycle reads. The quality of the raw sequencing data was checked using FastQC (version v0.11.3) to identify features of the data that may indicate quality issues (e.g. low-quality scores, over-represented sequences, and inappropriate GC content). Tuxedo Suite software package was used for alignment, differential expression analysis, and post-analysis diagnostics. Briefly, reads were aligned to the reference genome (UCSC mm10) using TopHat (version 2.0.13) and Bowtie2 (version 2.2.1). Cufflinks/Cuffdiff (version 2.1.1) was used to identify transcripts that had differential expression based on three criteria: test status = “OK”, FDR ≤ 0.05, and fold change ≥ ± 1.5. iPathwayGuide (version: 111725566, Advaita Corporation 2024) was used for gene ontology analysis.

## Results

### Differentially expressed mRNAs in primordial and primary follicles

In P8 mouse ovaries, primordial follicles reside in clusters in the ovarian cortex; primary follicles can be mechanically isolated and recognized based on their morphology and size (Figure 1 A-D). Results from the RNA-seq experiment revealed that, compared with primary follicles, 1306 mRNAs were significantly upregulated in ovarian cortex primordial follicles, whereas 1071 mRNAs were significantly downregulated (Figure 1E, Supplementary Tables 1 and 2). The top 20 mRNAs that had significantly upregulated expression in primordial follicles include four microRNAs, (Mi27b. Mi100, Mi3473c, Mi666), spermatogenesis- and oogenesis-specific basic helix-loop-helix 1, and 2 (*Sohlh1*, *Sohlh2*), reproductive homeobox 1 (*Rhox1*), and nerve growth factor receptor (*Ngfr*). The top 20 mRNAs that had significantly upregulated expression in primary follicles include ferritin domain containing 1 (*Ftdc1*), oogensin 1 (*Oog1*), PRAME like 25 (*Pramel25*), PRAME like 29 (*Pramel29*), and NLR family, pyrin domain containing 9B (*Nlrp9b*) (Table 1). Ingenuity pathway analysis (IPA) of differentially expressed mRNAs revealed that, at the transcription level, biological pathways that were significantly upregulated in primordial follicles include extracellular matrix (ECM) organization, axonal guidance signaling, elastic fiber formation, PTEN signaling, and response to elevated platelet cytosolic Ca^2+^ (Figure 2A, Supplementary Table 3). The pathways that were significantly upregulated in primary follicles include mitotic metaphase and anaphase, NRF2-mediated oxidative stress response, human embryonic stem cell pluripotency, protein ubiquitination pathway, and gluconeogenesis I (Figure 2B, Supplementary Table 4). The top 6 pathways of differentially expressed mRNAs in primordial and primary follicles are focal adhesion, ECM-receptor interaction, PI3K-Akt signaling pathway, small cell lung cancer, Rap1 signaling pathway, and AGE-RAGE signaling pathway in diabetic complications (Figure 2C).

**Figure 2.**
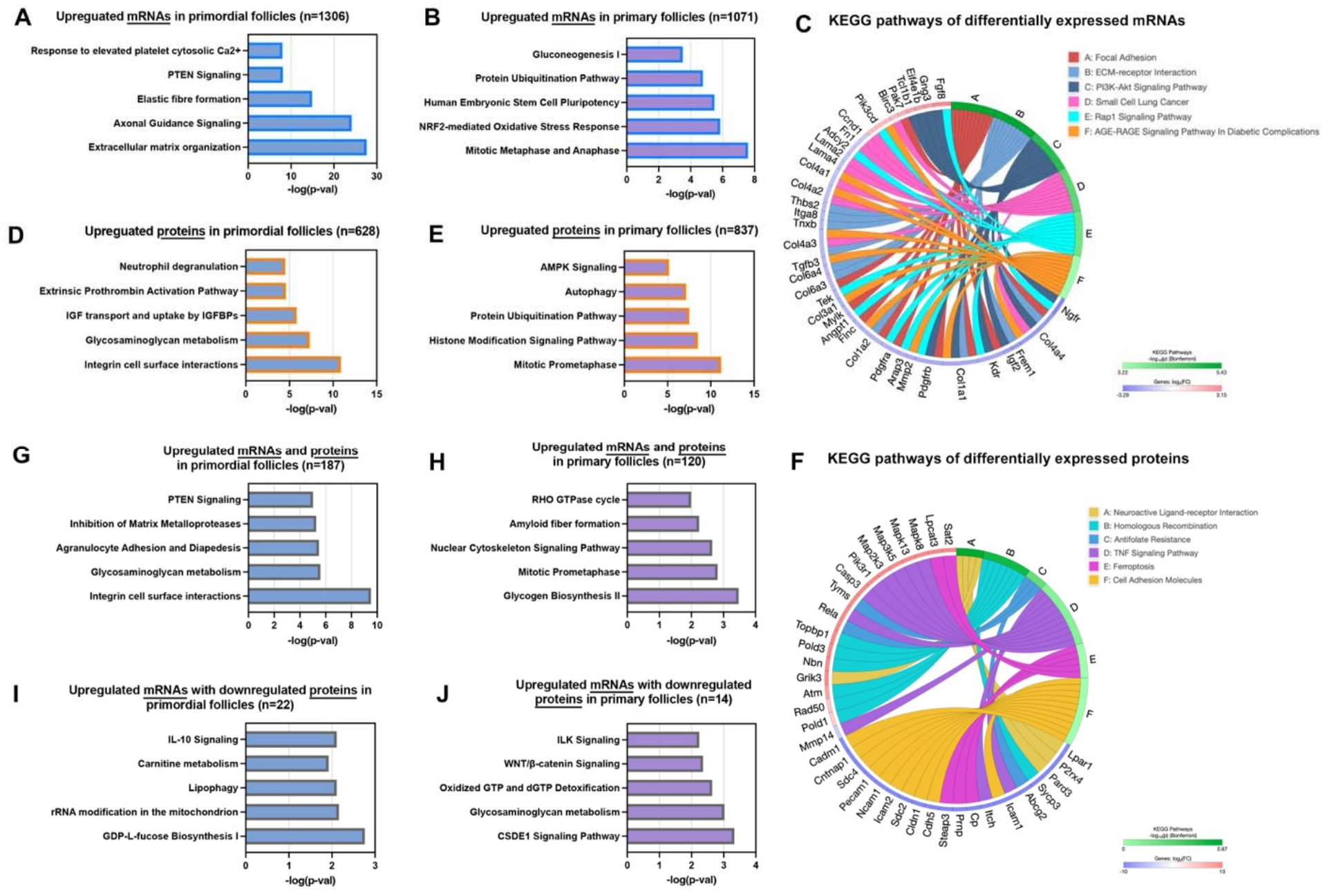
Biological pathways identified from the transcriptomic and proteomic profiling analysis. (A-B) Top five pathways of genes that had upregulated mRNA expression in primordial follicles (A) and primary follicles (B). (C) Top six pathways of differentially expressed mRNAs in primordial and primary follicles. (D-E) Top five pathways of genes that had upregulated protein expression in primordial follicles (D) and primary follicles (E). (F) Top six pathways of differentially expressed proteins in primordial and primary follicles. (G-H) Top five pathways of genes that had upregulated expression in both mRNAs and proteins in primordial follicles (G) and primary follicles (H). (I-J) Top five pathways of genes that had upregulated mRNA expression but downregulated protein expression in primordial follicles (I) and primary follicles (J).

**Table 1:** Top 20 mRNAs that had significantly upregulated expression in ovarian cortex primordial follicles or primary follicles.

| **mRNAs** | **Upregulated in primordial follicles** |  | **Upregulated in primary follicles** |  |
|---|---|---|---|---|
| **Total Quantity** | **1306** | **LogFC** | **1071** | **LogFC** |
| **Top 20 mRNAs** | MicroRNA 27b (Mi27b) | 9.597 | Ferritin domain containing 1 (Ftdc1) | 4.42 |
|  | MicroRNA 100 (Mi100) | 9.512 | Oogensin 1 (Oog1) | 4.207 |
|  | MicroRNA 3473c (Mi3473c) | 8.037 | PRAME like 25 (Pramel25) | 4.165 |
|  | MicroRNA 666 (Mi666) | 5.485 | PRAME Like 29 (Pramel29) | 4.092 |
|  | Spermatogenesis- and oogenesis-specific basic helix-loop-helix 2 (Sohlh2) | 3.558 | RIKEN cDNA E330011O21 gene (E330011O21Rik) | 4.043 |
|  | Reproductive homeobox 1 (Rhox1) | 3.347 | NLR family, pyrin domain containing 9B (Nlrp9b) | 3.903 |
|  | Nerve growth factor receptor (Ngfr) | 3.291 | Oogenesin 4 (Oog4) | 3.885 |
|  | Spermatogenesis- and oogenesis-specific basic helix-loop-helix 1 (Sohlh1) | 3.157 | F-box and WD-40 domain protein 14 (Fbxw14) | 3.823 |
|  | Potassium channel, subfamily K, member 2 (Knck2) | 3.108 | MicroRNA 1983 (Mir1983) | 3.789 |
|  | Coiled coil domain 201 (Ccdc201) | 3.086 | NLR family, pyrin domain containing 9A (Nlrp9a) | 3.746 |
|  | Epithelial cell adhesion molecule (Epcam) | 3.045 | F-box and WD-40 domain protein 28 (Fbxw28) | 3.708 |
|  | N-myc downstream regulated gene 1 (Ndrg1) | 2.891 | Predicted gene 1965 (Gm1965) | 3.581 |
|  | RNA binding motif protein 46 (Rbm46) | 2.888 | Oocyte specific homeobox 5 (Obox5) | 3.579 |
|  | Matrix G1a protein (Mgp) | 2.887 | F-box and WD-40 domain protein 20 (Fbxw20) | 3.571 |
|  | Flavin containing monooxygenase 1 (Fmo1) | 2.877 | F-box and WD-40 domain protein 16 (Fbxw16) | 3.447 |
|  | Synaptonemal complex protein 3 (Sycp3) | 2.838 | Transcription factor AP-2, epsilon (Tfap2e) | 3.444 |
|  | Collagen, type IV, alpha 4 (Col4a4) | 2.807 | Oocyte specific homeobox 1 (Obox1) | 3.415 |
|  | Fras1 related extracellular matrix protein 1 (Fmem1) | 2.775 | Oogenesin 3 (Oog3) | 3.393 |
|  | Decorin (Dcn) | 2.75 | Oocyte secreted protein 1 (Oosp1) | 3.393 |
|  | Immunoglobulin superfamily containing leucine-rich repeat (Islr) | 2.745 | Nucleosome assembly protein 1-like 5 (Nap1l5) | 3.288 |

**Table 2.** The top 20 proteins were present only in ovarian cortex primordial follicles or primary follicles.

| **Proteins** | **Present only in primordial follicles** | **Present only in primary follicles** |
|---|---|---|
| **Total Quantity** | **562** | **713** |
| **Top 20 proteins** | Histone H2B type 3-B (H2B3B) | Tubulin beta-2A chain (TBB2A) |
|  | Histone H3.3 (H3.3) | Tubulin alpha-1C chain (TBA1C) |
|  | Epithelial membrane protein 2 (EMP2) | Astacin-like metalloendopeptidase (ASTL) |
|  | Myosin regulatory light polypeptide 9 (MYL9) | 60S ribosomal protein L39 (RL39) |
|  | Guanine nucleotide-binding protein G(I)/G(S)/G(O) subunit gamma-2 (GRG2) | Eukaryotic translation initiation factor 4E type 1B (I4E1B) |
|  | Neurocalcin-delta (NCALD) | Prefoldin subunit 2 (PFD2) |
|  | Gamma-glutamyltransferase 5 (GGT5) | Tubulin-specific chaperone A (TBCA) |
|  | RNA-binding protein with multiple splicing (RBPMS) | Developmental pluripotency-associated protein 5A (DPA5A) |
|  | Prolargin (PRELP) | Small ubiquitin-related modifier 3 (SUMO3) |
|  | ATP synthase subunit a (ATP6) | Phosphoribosyl pyrophosphate synthase-associated protein 2 (KPRB) |
|  | Metalloreductase (STEAP3) | Thymosin beta-10 (TYB10) |
|  | Poly(rC)-binding protein 3 (PCBP3) | Transcription factor MafG (MAFG) |
|  | CD81 antigen (CD81) | Protein CEBPZOS (CEBOS) |
|  | Interferon-induced transmembrane protein 3 (IFM3) | YTH domain-containing family protein 1 (YTHD1) |
|  | Tropomyosin beta chain (TPM2) | Eukaryotic translation initiation factor 4E transporter (4ET) |
|  | Nuclear factor 1 X-type (NFIX) | Small integral membrane protein 4 (SMIM4) |
|  | Beta-2-glycoprotein 1 (APOH) | Estradiol 17-beta-dehydrogenase 1 (DHB1) |
|  | Vesicle-associated membrane protein 2 (VAMP2) | Allograft inflammatory factor 1-like (AIF1L) |
|  | Cytochrome c oxidase assembly factor 6 homolog (COA6) | Ribonuclease UK114 (UK114) |
|  | Glutathione peroxidase 3 (GPX3) | Guanine nucleotide-binding protein G(I)/G(S)/G(O) subunit gamma-7 (GBG7) |

### Differentially expressed proteins in primordial and primary follicles

Results from the proteomic profiling experiment revealed that 562 and 713 proteins were present only in primordial follicles and primary follicles, respectively (Supplementary Tables 5 and 6). The top 20 proteins present only in primordial follicles include histone H2B type 3-B (H2B3B), histone H3.3 (H3.3), epithelial membrane protein 2 (EMP2), myosin regulatory light polypeptide 9 (MYL9), and guanine nucleotide-binding protein G(I)/G(S)/G(O) subunit gamma-2 (GRG2). The top 20 proteins presented only in primary follicles include tubulin beta-2A chain (TBB2A), tubulin alpha-1C chain (TBA1C), astacin-like metalloendopeptidase (ASTL), 60S ribosomal protein L39 (RL39), and eukaryotic translation initiation factor 4E type 1B (I4E1B) (Table 2). In addition, 66 and 124 proteins were significantly upregulated in primordial follicles and primary follicles, respectively (Supplementary Tables 5 and 6). IPA analysis of differentially expressed proteins revealed that, at the translation level, biological pathways significantly upregulated in primordial follicles include integrin cell surface interactions, glycosaminoglycan metabolism, IGF transport and uptake by IGFBPs, the extrinsic prothrombin activation pathway, and neutrophil degranulation (Figure 2D, Supplementary Table 7); biological pathways significantly upregulated in early developing follicles include mitotic prometaphase, histone modification signaling pathway, protein ubiquitination pathway, autophagy, and AMPK signaling (Figure 2E, Supplementary Table 8). The top 6 pathways of differentially expressed proteins in primordial and primary follicles are neuroactive ligand-receptor interaction, homologous recombination, antifolate resistance, TNF signaling pathway, ferroptosis, and cell adhesion molecules (Figure 2F).

### Genes had upregulated expression at both mRNA and protein levels

We analyzed mRNA and protein expression in parallel, and found that at both the mRNA and protein levels, 187 genes were significantly upregulated in primordial follicles. These genes include tumor necrosis factor receptor superfamily member 16 (*Ngfr*), flavin-containing monooxygenase 1 (*Fmo1*), synaptonemal complex protein 3 (*Sycp3*), immunoglobulin superfamily containing leucine-rich repeat protein (*Islr*), and pleiotrophin (*Ptn*) (Table 3, Supplementary Table 9). The biological pathways primarily represented by these 187 genes include integrin cell surface interactions, glycosaminoglycan metabolism, agranulocyte adhesion and diapedesis, inhibition of matrix metalloproteases, and PTEN signaling (Figure 2G, Supplementary Table 10). We found that 120 genes were significantly upregulated in primary follicles at both the mRNA and protein levels, including NLR family pyrin domain containing 9 (*Nlrp9b*), nucleosome assembly protein 1 like 5 (*Nap1l5*), NLR family pyrin domain containing 4a (*Nlrp4a*), eukaryotic transcription initiation factor 4E family member 1B (*Eif4e1b*), and hydroxysteroid 17-beta dehydrogenase 1 (*Hsd17b1*) (Table 3, Supplementary Table 11). The biological pathways primarily represented by these 120 genes include glycogen biosynthesis II, mitotic prometaphase, nuclear cytoskeleton signaling pathway, amyloid fiber formation, and RHO GTPase cycle (Figure 2H, Supplementary Table 12).

**Table 3.** The top 10 genes that were significantly upregulated in both mRNA and protein expression in ovarian cortex primordial or primary follicles.

| **Both mRNAs and proteins** | ***Upregulated in primordial follicles*** |  | ***Upregulated in primary follicles*** |  |
|---|---|---|---|---|
| **Total Quantity** | **187** | **LogFC (mRNAs)** | **120** | **LogFC (mRNAs)** |
| **Top 10** | Tumor necrosis factor receptor superfamily member 16 (Ngfr) | 3.291 | NLR family pyrin domain containing 9 (Nlrp9b) | 3.903 |
|  | Flavin-containing monooxygenase 1 (Fmo1) | 2.877 | Nucleosome assembly protein 1 like 5 (Nap1l5) | 3.288 |
|  | Synaptonemal complex protein 3 (Sycp3) | 2.838 | NLR family pyrin domain containing 4a (Nlrp4a) | 2.868 |
|  | Immunoglobulin superfamily containing leucine-rich repeat protein (Islr) | 2.745 | Eukaryotic transcription initiation factor 4E family member 1B (Eif4e1b) | 2.54 |
|  | Pleiotrophin (Ptn) | 2.713 | Hydroxysteroid 17-beta dehydrogenase 1 (Hsd17b1) | 2.509 |
|  | Reversion-inducing cysterine-rich protein with Kazal motifs (Reck) | 2.663 | Myo-inositol oxygenase (Miox) | 2.311 |
|  | PTB domain-containing engulfment adapter protein 1 (Gulp1) | 2.626 | Anti-mullerian hormone (Amh) | 2.285 |
|  | Microfibril-associated glycoprotein 4 (Mfap4) | 2.554 | Sin3A associated protein 30 (Sap30) | 2.215 |
|  | Four and a half LIM domains protein 2 (Fhl2) | 2.54 | Prostaglandin reductase 1 (Ptgr1) | 2.196 |
|  | CXADR-like membrane protein (Clmp) | 2.519 | Contactin 4 (Cntn4) | 2.039 |

### Genes had upregulated mRNA expression but downregulated protein expression

The comparative analysis of mRNA and protein expressions also revealed genes with contrasting expression at mRNA and protein levels. In primordial follicles, 22 genes had significantly upregulated mRNA expression but downregulated protein expression. These genes include vacuolar protein sorting-associated protein 8 homolog (*Vps8*), GDP-mannose 4,6 dehydratase (*Gmds*), zinc finger ZZ-type and EF-hand-domain-containing protein 1 (*Zzef1*), laminin subunit gamma-3 (*Lamc3*), and 5’-AMP-activated protein kinase subunit gamma-2 (*Prkag2*) (Table 4, Supplementary Table 13). These 22 genes were primarily mapped to the following biological pathways: GDP-L-fucose biosynthesis I, rRNA modification in the mitochondrion, lipophagy, carnitine metabolism, and IL-10 signaling (Figure 2G, Supplementary Table 14). In primary follicles, 14 genes had significantly upregulated mRNA expression but downregulated protein expression. These genes include antithrombin-III (*Serpinc1*), polyadenylate-binding-protein-interacting protein 2B (*Paip2b*), zinc finger CCHC domain-containing protein 10 (*Zcchc10*), protein mono-ADP-ribosyltransferase PARP12 (*Parp12*), and polycomb group RING finger protein 1 (*Pcgf1*) (Table 4, Supplementary Table 15). These 14 genes fall into the following biological pathways: GDP-L-fucose biosynthesis I, rRNA modification in the mitochondrion, lipophagy, carnitine metabolism, and IL-10 signaling (Figure 2I). These 14 genes primarily fall into the following biological pathways: CSDE1 signaling pathway, glycosaminoglycan metabolism, oxidized GTP and dGTP detoxification, WNT/b-catenin signaling, and ILK signaling (Figure 2J, Supplementary Table 16).

**Table 4.**
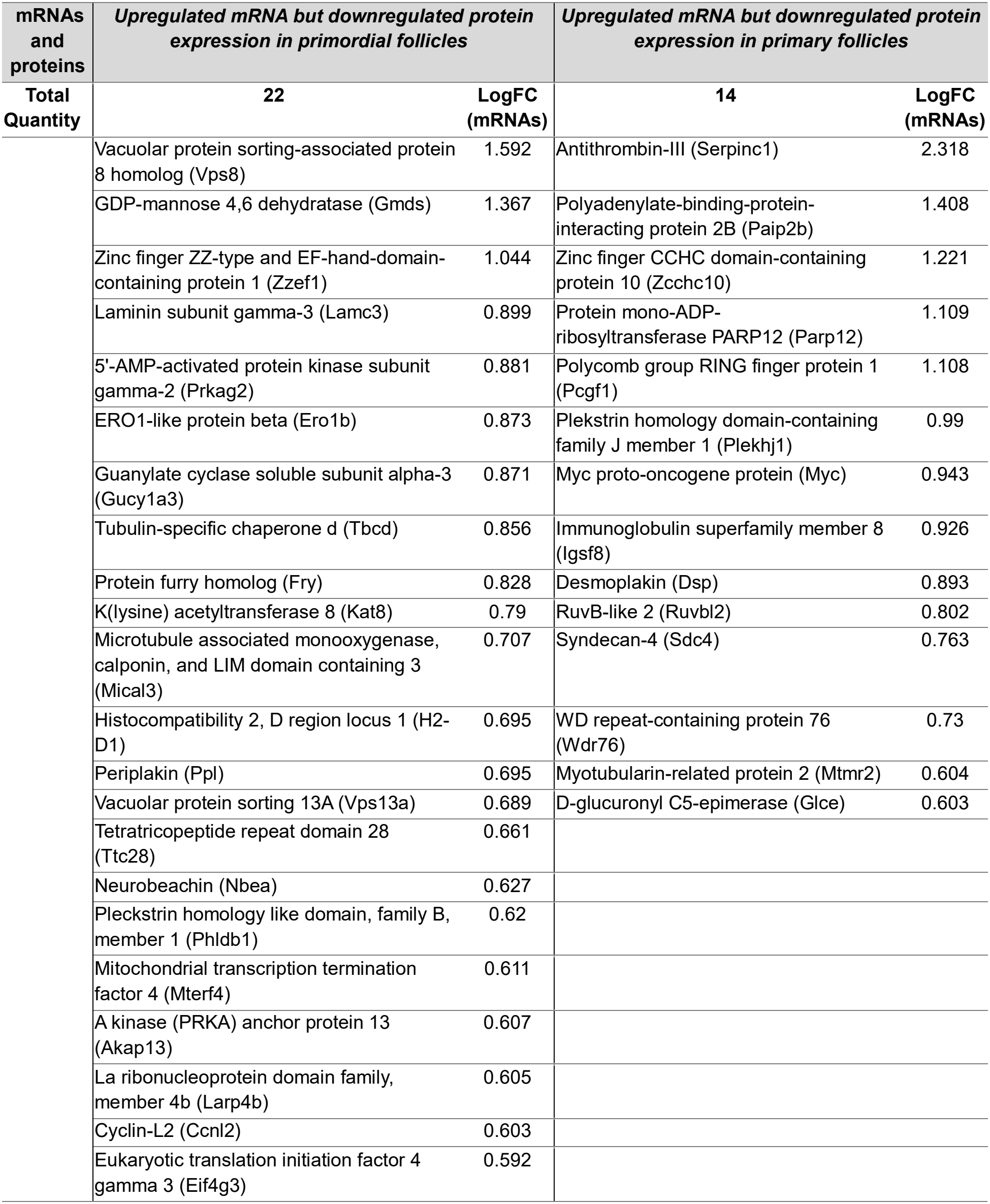
Genes that were significantly upregulated in mRNA expression but downregulated in protein expression in ovarian cortex primordial follicles or primary follicles.

| **mRNAs and proteins** | ***Upregulated mRNA but downregulated protein expression in primordial follicles*** |  | ***Upregulated mRNA but downregulated protein expression in primary follicles*** |  |
| **Total Quantity** | **22** | **LogFC (mRNAs)** | **14** | **LogFC (mRNAs)** |
|---|---|---|---|---|
|  | Vacuolar protein sorting-associated protein 8 homolog (Vps8) | 1.592 | Antithrombin-III (Serpinc1) | 2.318 |
|  | GDP-mannose 4,6 dehydratase (Gmds) | 1.367 | Polyadenylate-binding-protein-interacting protein 2B (Paip2b) | 1.408 |
|  | Zinc finger ZZ-type and EF-hand-domain-containing protein 1 (Zzef1) | 1.044 | Zinc finger CCHC domain-containing protein 10 (Zcchc10) | 1.221 |
|  | Laminin subunit gamma-3 (Lamc3) | 0.899 | Protein mono-ADP-ribosyltransferase PARP12 (Parp12) | 1.109 |
|  | 5'-AMP-activated protein kinase subunit gamma-2 (Prkag2) | 0.881 | Polycomb group RING finger protein 1 (Pcgf1) | 1.108 |
|  | ERO1-like protein beta (Ero1b) | 0.873 | Plekstrin homology domain-containing family J member 1 (Plekhj1) | 0.99 |
|  | Guanylate cyclase soluble subunit alpha-3 (Gucy1a3) | 0.871 | Myc proto-oncogene protein (Myc) | 0.943 |
|  | Tubulin-specific chaperone d (Tbcd) | 0.856 | Immunoglobulin superfamily member 8 (Igsf8) | 0.926 |
|  | Protein furry homolog (Fry) | 0.828 | Desmoplakin (Dsp) | 0.893 |
|  | K(lysine) acetyltransferase 8 (Kat8) | 0.79 | RuvB-like 2 (Ruvbl2) | 0.802 |
|  | Microtubule associated monooxygenase, calponin, and LIM domain containing 3 (Mical3) | 0.707 | Syndecan-4 (Sdc4) | 0.763 |
|  | Histocompatibility 2, D region locus 1 (H2-D1) | 0.695 | WD repeat-containing protein 76 (Wdr76) | 0.73 |
|  | Periplakin (Ppl) | 0.695 | Myotubularin-related protein 2 (Mtmr2) | 0.604 |
|  | Vacuolar protein sorting 13A (Vps13a) | 0.689 | D-glucuronyl C5-epimerase (Glce) | 0.603 |
|  | Tetratricopeptide repeat domain 28 (Ttc28) | 0.661 |  |  |
|  | Neurobeachin (Nbea) | 0.627 |  |  |
|  | Pleckstrin homology like domain, family B, member 1 (Phldb1) | 0.62 |  |  |
|  | Mitochondrial transcription termination factor 4 (Mterf4) | 0.611 |  |  |
|  | A kinase (PRKA) anchor protein 13 (Akap13) | 0.607 |  |  |
|  | La ribonucleoprotein domain family, member 4b (Larp4b) | 0.605 |  |  |
|  | Cyclin-L2 (Ccnl2) | 0.603 |  |  |
|  | Eukaryotic translation initiation factor 4 gamma 3 (Eif4g3) | 0.592 |  |  |

## Discussion

### Dormant primordial follicles remain transcriptionally and translationally active

Compared with primordial follicles, the primary follicle contains a growing oocyte with enlarged nucleus and cytoplasmic volumes. Granulosa cells in primary follicles also undergo rapid proliferation^3^. Using an RNA-seq approach, we observed a comparable number of significantly up-regulated mRNAs in primordial follicles (1306) and primary follicles (1071) (Figure 1E). This result is consistent with findings from a previous study by Lintern-Moore and Moore that measured endogenous RNA polymerase activity using a cytochemical assay. They found that oocytes enclosed in non-growing primordial follicles (surrounded by 2-8 follicle cells) had relatively constant levels of nucleolar and nucleoplasmic RNA polymerase activities. In the oocytes that have initiated development (surrounded by 9 follicle cells), there was a 65% increase in RNA polymerase activity specifically in the oocyte nucleolus. Nucleoplasmic RNA polymerase activity remained constant up to 10 follicle cells and increased significantly in follicles containing 16 follicle cells, which are late-stage primary follicles^3^. These results indicate that although oocytes in primordial follicles remain dormant, with no growth in cell volume, and non-proliferative pregranulosa cells, active transcription in these cells is needed to maintain certain cellular functions. Our iPathway analysis suggests that these cellular functions primarily involve regulating primordial follicle dormancy through two established signaling mechanisms: the PTEN pathway (PTEN signaling, response to elevated platelet cytosolic Ca^2+^) and mechanical stress (ECM organization, axonal guidance signaling, and elastic fiber formation) (Figure 2A)^12,46^. This result is also consistent with molecular features of ECM binding and collagen binding in early mouse oocytes revealed by a single-cell RNA-seq study^47^. Our analysis revealed that 837 proteins showed significantly upregulated expression in primary follicles, compared with 628 proteins in primordial follicles. Considering comparable levels of transcription in primordial and primary follicles revealed by RNA-seq, this result suggests that enhanced translation may occur in primary follicles.

### Translational regulation may be actively involved in primordial follicle and primary follicle development

Our analysis revealed that among 1306 genes with significantly upregulated mRNA expression in primordial follicles, 187 (14.3%) showed significantly upregulated protein expression; and that among 1071 genes with significantly upregulated mRNA expression in primary follicles, 120 (11.2%) had significantly upregulated protein expression. These results suggest that the majority of the gene expression in both primordial and primary follicles may be regulated at the translation level. In primordial follicles, the genes that had minimal translational regulation (genes with both regulated mRNA and protein expression) are the ones known to play a key role in maintaining primordial follicle dormancy. These genes were mapped to pathways involving PTEN signaling and ECM organization (inhibition of matrix metalloproteases^48^, glycosaminoglycan metabolism^49^, and integrin cell surface interaction ^50^). The agranulocyte adhesion and diapedesis pathway is involved in tissue remodeling and inflammation^51,52^. In primary follicles, the genes with minimal translational regulation were mapped to glycogen biosynthesis, cell proliferation and growth (Mitotic prometaphase, RHO GTPase cycle, nuclear cytoskeleton signaling pathway), and Amyloid fiber formation, which is involved in ECM organization, particularly extracellular fibril deposition^53–56^. The function of these pathways is consistent with oocyte growth and follicle cell proliferation in primary follicles.

In primordial follicles, the genes with translational repression (upregulated mRNA expression but downregulated protein expression) were mapped to GDP-L-fucose biosynthesis, which is involved in glycan modifications that are often regulated during cell differentiation; rRNA modification in the mitochondrion, which is involved in regulating mitochondrial rRNA stability and its correct function, consequently mitoribosome synthesis and mitochondrial function; lipophagy, which is essential for maintaining homeostasis of lipid droplets, which are dynamic organelles that store triglycerides and are critical to cell death; carnitine metabolism, which is involved in fatty acid metabolism; IL-10 signaling, which is associated with cell survival and proliferation^57–60^. This result is consistent with a previous protein profiling study, in which lower levels of glycolysis and fatty acid metabolism in oocytes of primordial follicles compared with primary follicles were observed in oocytes isolated from neonatal mice^61^.

In the primary follicles, the genes with significant translational repression were mapped to the CSDE1 signaling pathway, which is involved in regulating embryonic development and plays a critical role in inhibiting ESCs from differentiating into other lineages in mice and humans; Glycosaminoglycan (GAG) metabolism, which is involved in signaling processes in the ECM; oxidized GTP and dGTP detoxification, which is involved in reducing DNA replication and transcription errors; WNT/b-catenin signaling, which is essential for embryonic development and adult tissue homeostasis and regeneration; and ILK (integrin-linked kinase) signaling, which is multifunctional molecular actor and regulates cell proliferation, survival, differentiation, migration, invasion, and angiogenesis ^62–66^. These processes are consistent with oocyte growth and granulosa cell proliferation in primary follicles.

### Limitations of the approach used in the present study

The results in the present study should be interpreted with the following technique limitations in mind: Firstly, there may be differences between first-wave follicle activation and follicle activation in adult ovaries. For instance, follicle dormancy in prepubertal and adult mouse ovaries may be regulated differently. A study by John G.B et al. showed that FOXO3 protein was in both the cytoplasm and nucleus in the oocytes of primordial follicles in P3 to P7 mouse ovaries and became localized only to the nucleus in the oocytes of primordial follicles in adult ovaries ^13^. In addition, follicle development in prepubertal ovaries may be regulated differently compared with that in adult mice, where the feedback loop between pituitary gonadotropins and ovaries is well established. Secondly, isolating a large number of primordial follicles from adult mouse ovaries for molecular profiling is technically challenging. Due to this technical difficulty, we isolated cortex primordial follicles and primary follicles from postnatal day 8 mouse ovaries, in which these two populations of follicles are highly enriched ^67^. We used primordial follicles in clusters because isolating individual follicles requires enzymatic digestion, which compromises follicle viability. However, it is inevitable that interstitial cells around primordial follicles were profiled in our analysis. We collected individual isolated primary follicles by size. Thus, primary follicles at the early stage of activation and late stage of activation, as indicated by their sizes in Figure 1D, were pooled and profiled together. Third, our bulk profiling approaches had limited precision. Primordial and primary follicles were profiled as two populations; thus, the results cannot be used to interpret translational regulation within individual follicles.

In summary, through a comparative analysis of the transcriptomes and proteomes of primordial and primary follicles in mice, the present study provides a dataset of genes that may be differentially regulated at the mRNA and protein levels between dormant primordial follicles and activated growing primary follicles. This knowledge may help us understand differential transcriptional and translational regulation at the single-cell level using advanced spatial mRNA, protein, and ribosome profiling approaches^68–75^.

## Data Availability

The RNA-seq data underlying this article are available at Gene Expression Omnibus (GEO) (accession number: GSE361501). The data underlying this article are available in the article and in its online supplementary material.

## Acknowledgments

None

## Disclosure of potential conflicts of interest

The authors have no conflicts of interest to disclose

## Author contributions

SK: data analysis and manuscript writing; KY: data analysis and manuscript writing; EP: data collection and manuscript writing; EDM: data analysis; FW: data analysis; GD: data collection; LL: data collection, data analysis, manuscript writing, project management.

## Notes

### Competing Interest Statement

The authors have declared no competing interest.

### Funding

- NIH Common Fund: R35GM158131

